# *Fusobacterium nucleatum*-derived 2-hydroxybutyric acid drives metastasis in colorectal cancer

**DOI:** 10.64898/2026.11.27.769625

**Authors:** My-Lan Pianka, Xuelei Zhang, Lan-Sun Chen, Thi Trang Le, Tim Krause, Lukas F. Mager, Tim Schmäche, Daniel E. Stange, Nikita Denisov, Fabian Springer, Alina Batzilla, Michael Buettner, Sylvia Olberg, Katharina Tillmanns, Michael Zimmermann, Georg Zeller, Vibor Laketa, Mathias Heikenwaelder, Alexander H. Dalpke, Christoph K. Stein-Thoeringer

**Author notes:** Corresponding author: My-Lan Pianka, MD Heidelberg University Hospital Im Neuenheimer Feld 324 69120 Heidelberg.

## Abstract

**Background and aims:** Colorectal cancer (CRC) progression is shaped by inflammatory and metabolic stress responses, yet how metabolic products of CRC-associated bacteria modulate stress-adaptive programs in malignant cells remains incompletely understood. Given the roles of Nrf2 and ATF3 in tumor-cell adaptation to stress, we investigated whether *Fusobacterium nucleatum* (Fn) engages these stress responses through bacterial metabolic effectors and influences CRC progression.

**Methods:** Human CRC transcriptomic and microbial data were analyzed for Nrf2- and ATF3-associated stress-response signatures. Fn-CRC cell co-culture, ATF3-guided activity-based fractionation, and untargeted metabolomics were used to identify bioactive bacterial metabolites. Metabolic and tumor-associated phenotypes were assessed in CRC cells, patient-derived organoids, and a germ-free and a gnotobiotic mouse model of liver metastasis.

**Results:** Nrf2- and ATF3-associated stress-response signatures were increased in primary CRC compared with adjacent tissue and showed positive associations with *Fusobacterium* abundance within primary tumors. Activity-guided metabolite discovery revealed 2-hydroxybutyric (2-HB) acid as a candidate Fn-derived metabolite that induced ATF3 expression in CRC cells. Threonine supplementation increased 2-HB abundance and ATF3-inducing activity of Fn-conditioned medium. 2-HB enhanced mitochondrial respiration and tumor-cell migration. In germfree and gnotobiotic mice, Fn colonization and 2-HB administration increased hepatic metastatic burden after splenic tumor cell injections. Fn colonization was accompanied by increased 2-HB abundance in intestinal samples and plasma. 2-HB induced ATF3 expression in patient-derived CRC organoids, but not in non-malignant colonic cell models.

**Discussion:** In this study we identified 2-HB as a Fn-associated metabolic effector that engages tumor-cell stress responses and promotes phenotypes associated with CRC progression, linking bacterial metabolism to malignant-cell adaptation and metastatic outgrowth.

## Introduction

Colorectal cancer (CRC) ranks as the third most common cancer type and second leading cause of cancer-related deaths in western countries^1, 2^. While hereditary syndromes account for only a small proportion of CRC cases^3^, chronic intestinal inflammation, particularly in the context of inflammatory bowel disease, is an established risk factor for colorectal carcinogenesis^4^. Persistent inflammation promotes epithelial damage and oxidative stress and shapes a tumor-promoting microenvironment involving immune, stromal, and microbial components^5^. A key regulator of the cellular response to oxidative stress is the transcription factor Nrf2 (nuclear factor erythroid 2-related factor 2)^6–8^. Under homeostatic condition, Nrf2 serves as a regulator of antioxidant responses, protecting cells from oxidative and inflammatory damage. However, during chronic inflammation, persistent Nrf2 activation may paradoxically promote tumorigenesis by supporting the survival of damaged or premalignant cells, driving metabolic reprogramming, and contributing to immune evasion and chemoresistance^9–12^. These pro-tumorigenic effects are associated with a broader transcriptional output that extends beyond canonical antioxidant genes^13^. Among these, ATF3 (Activating Transcription Factor 3) has emerged as an important mediator of stress responses in cancer^14, 15^. As a stress-responsive transcription factor, ATF3 integrates oxidative, inflammatory, and metabolic signals to shape adaptive cellular responses^16^. In cancer, ATF3 has been implicated in regulating cell migration, invasion, and other processes associated with tumor progression^15, 17, 18^. Nrf2 has also been reported to regulate alternative promoter usage within the ATF3 locus, giving rise to ATF3 isoforms such as ΔZip2 with pro-tumorigenic functions^19, 20^. Importantly, microbiota-derived metabolites such as Urolithin A, 5-MIAA and DOPAC have been shown to activate Nrf2 signaling, highlighting a potential link between the gut microbiome and host stress response pathways^7, 21–24^. These observations are particularly relevant given that specific CRC-associated bacteria, including *Fusobacterium nucleatum* (Fn), *enterotoxigenic Bacteroides fragilis*, and *pks+ Escherichia coli*, can promote colorectal tumorigenesis through mechanisms involving inflammation, genotoxicity, and modulation of host signaling pathways^25–27^. Fn represents one of the most extensively studied CRC-associated bacterial species with increased tumor-associated abundance linked to poor prognosis, recurrence, and chemotherapy resistance^9, 28^. Experimental studies further implicate direct bacteria-host interactions, including inflammatory signaling, tumor-cell adhesion, and invasion, in Fn-associated tumor-promoting effects^10–13^. Preliminary findings suggested that Fn also activates Nrf2 signaling in CRC cells in vitro^29^. However, the bacterial effectors underlying this response and whether ATF3-associated stress responses are also affected remain unknown. While previous studies have largely focused on direct bacteria-host interactions, including tumor-cell adhesion and invasion, the contribution of soluble, Fn-derived metabolic factors to CRC progression and tumor-cell stress adaptation remains poorly understood and is therefore addressed in the present study.

## Materials & methods

### Host gene expression quantification and taxonomic profiling from TCGA data

RNA sequencing (RNA-seq) and matched whole-exome sequencing (WEx-seq) data from The Cancer Genome Atlas colon and rectal adenocarcinoma datasets (TCGA-COREAD) were downloaded as BAM files from the Genomic Data Commons (GDC) Data Portal^30^ and converted to FASTQ format using samtools fastq^31^. Reads were preprocessed using BBDuk (BBMap v38.91) for quality trimming (qtrim=rl, trimq=3), adapter removal (ktrim=r, k=23, mink=11, hdist=1, tpe=true, tbo=true), additional trimming and low-complexity filtering (ftm=5, entropy=0.5, entropywindow=50, entropyk=5), and exclusion of reads with a mean quality below 25 or a length below 45 bp. RNA-seq reads were aligned to GRCh38.d1.vd1 using STAR v2.7.10b in two-pass mode^32^, with gene-level counts generated using STAR’s GeneCounts functionality and GENCODE v36 annotations^33^.

Taxonomic profiling used WXS data, from which bacterial sequences have previously been recovered^34^. Reads were first aligned to GRCh38.d1.vd1 using BWA-MEM^35^, and host-unmapped reads were processed using PathSeq-T2T^36^, including additional host-read subtraction against T2T-CHM13v2.0^37^ and taxonomic classification of the remaining reads using Kraken2^38^.

### Association of host gene expression with tissue microbiome composition

Bacterial genus-level relative abundances were derived from WEx-seq samples with at least 500 bacterial reads, filtered for prevalence (≥0.1% relative abundance in ≥10% of samples), and log10-transformed after addition of a pseudocount (10⁻⁴). Protein-coding RNA-seq data were filtered for lowly expressed genes using edgeR (filterByExpr)^39^, TMM-normalized (calcNormFactors), and transformed to log2 counts per million (log-CPM). Literature-guided Nrf2- and ATF3-associated stress-response signatures were defined based on genes^40–49^ previously reported to be associated with the respective stress-response programs, with the individual genes and supporting references provided in Table 1. Signature scores were calculated as the mean log-CPM expression of the respective genes. ATF3 and NFE2L2 transcription-factor activities were inferred using decoupleR^50^ with the CollecTRI regulatory network. Group differences were assessed using linear models, and associations between transcriptional features and bacterial abundance were assessed using Pearson correlation.

**Table 1:** Genes included in the literature-guided transcriptional signatures.

| **Signature** | **Gene** | **Ref** | **Signature** | **Gene** | **Ref** |
|---|---|---|---|---|---|
| NFE2L2 | GCLC | <sup>40</sup> | ATF3 | PPP1R15A | <sup>41</sup> |
|  | GCLM | <sup>40</sup> |  | GADD45A | <sup>41</sup> |
|  | NQO1 | <sup>40</sup> |  | DDIT3 (CHOP) | <sup>42</sup> |
|  | SLC7A11 | <sup>43</sup> |  | FOS | <sup>44</sup> |
|  | TXNRD1 | <sup>45</sup> |  | JUNB | <sup>46</sup> |
|  | TALDO1 | <sup>47</sup> |  | CXCL2 | <sup>48</sup> |
|  | SRXN1 | <sup>49</sup> |  |  |  |
|  | HMOX1 | <sup>40</sup> |  |  |  |

### Cell lines and culture

Human CRC cell lines HCT116 and RKO and the non-transformed colon epithelial cell line CCD841 CoN were obtained from ATCC; murine MC38 CRC cells were obtained from Kerafast (ENH204-FP). Cells were cultured at 37°C and 5% CO₂ in McCoy’s 5A with 10% FCS (HCT116), EMEM with 10% FCS (RKO and CCD841 CoN), or DMEM with 10% FCS and 1% NEAA (MC38).

All media contained 1% penicillin/streptomycin. Cells were used within 3-15 passages after thawing and routinely tested negative for mycoplasma.

### Human colonic organoids

Human patient derived CRC and healthy colonic organoids were established as previously described^51^. CRC organoids from three individual patients included one KRAS wild-type and two KRAS-mutant models (Q61K and G12D). Briefly, freshly resected tissue was mechanically dissociated and enzymatically digested with Dispase II and collagenase. Isolated cells were embedded in Matrigel (Corning) or Cultrex RGF Basement Membrane Extract (Bio-Techne) and maintained in complete CRC organoid medium containing Wnt surrogate, R-spondin-1, Noggin, B-27, nicotinamide, gastrin, N-acetyl-L-cysteine, EGF, SB202190, prostaglandin E2, and A83-01. Organoids were passaged approximately weekly according to individual growth rates.

### Bacteria culture and preparation of conditioned media (CM)

*Fusobacterium nucleatum* ATCC 25586 (Fn), *non-enterotoxigenic Bacteroides fragilis* ATCC 25285 (NTBF), *Parvimonas micra* ATCC 33270 (Pm) were obtained from ATCC and cultured under anaerobic conditions in a Coy anaerobic chamber (Coy Laboratory Products) at 37 °C in an atmosphere composed of 95% N₂/5% H₂ (forming gas) supplemented with 5% CO₂. Bacteria were grown on Schaedler agar (SCS) plates or in thioglycolate broth. For generating CM, bacterial strains were cultured on SCS agar plates, and single colonies were inoculated into thioglycolate broth and grown to an optical density (OD₆₀₀) of 0.7-1.0 depending on the experiment. Cultures were centrifuged to pellet bacteria, and the supernatant was collected and sterile-filtered through 0.22 μm membrane to remove residual cells. CM were used immediately or stored in -80°C.

For comparative metabolite profiling across additional bacterial species, *Fusobacterium animalis* ATCC 51191, *Fusobacterium gonidiaformans* DSM 19810, *Fusobacterium vincentii* ATCC 51190, *Peptostreptococcus anaerobius* DSM 2949, and *Peptostreptococcus stomatis* DSM 17678 were purchased from the DSMZ-German Collection of Microorganisms and Cell Cultures GmbH in freeze-dried form, revived and validated by 16S ribosomal (r)RNA sequencing before further usage. Strains were streaked on mGAM plates and single colonies were cultured anaerobically in Gut-Microbiota medium (GMM)^52^. Culture supernatants were collected after 24 h and 48 h of growth, filtered through 0.22 μm membrane, and subjected to metabolite analysis by GC-MS/MS. These samples were collected after a fixed incubation period and were not normalized to bacterial biomass.

### MALDI-TOF identification of bacteria

Bacterial colonies were identified by MALDI-TOF mass spectrometry using a microflex LT/SH system (Bruker Daltonics, Bremen, Germany) according to the manufacturer’s instructions. Colonies were prepared on a steel target using formic acid and HCCA matrix, and spectra were analyzed using MALDI Biotyper software and the manufacturer’s database and scoring criteria.

### Coculture in modified iHACS

A modified Intestinal Hemi-Anaerobic Coculture System (iHACS), adapted from Sasaki et al.^53^ was used to establish cocultures of CRC cell lines with obligate anaerobic bacteria. CRC cells (3 × 10⁴ cells/insert) were seeded in 24-well Millicell transwell inserts and cultured overnight. Log-phase bacterial cultures were collected, resuspended in antibiotic-free cell medium, and added to the apical compartment containing CRC cells. The apical medium was pre-equilibrated anaerobically, whereas the basal compartment contained aerobic antibiotic-free medium. Inserts were sealed with butyl rubber plugs to maintain apical anaerobiosis and incubated at 37°C and 5% CO₂ aerobically for the indicated periods.

### Fractionation of bacterial CM

CM was fractionated by molecular weight using centrifugal filters (Vivaspin, Sartorius; 3-100 kDa cutoffs), and retentates and filtrates were tested for ATF3-inducing activity. The <3-kDa fraction was further separated using Zeba desalting columns (Thermo Fisher Scientific). The initial flow-through was collected, followed by PBS elution and centrifugation to recover column-retained small molecules. Both fractions were tested for ATF3-inducing activity, and the active column-retained fraction was subjected to subsequent metabolomic analysis.

### Semi-targeted metabolomics analysis of bacterial CM by GC-MS/MS

Semi-targeted metabolomic profiling was performed for activity-guided metabolite discovery, nutrient-manipulation experiments, and comparison of Fn isolates cultured to a defined optical density. Frozen bacterial CM was extracted with methanol containing ribitol as internal standard, followed by chloroform/water phase separation. The polar fraction was dried and derivatized using methoxyamine hydrochloride and N-methyl-N-(trimethylsilyl)trifluoroacetamide (MSTFA). Metabolites were analyzed by GC-MS/MS (TQ8040-NX, Shimadzu) using an Rxi-5Sil MS column (Restek) in MRM mode with the Shimadzu Smart Metabolite Database. Data were processed using LabSolutions Insight (Shimadzu).

### Targeted metabolomics analysis of bacterial CM by GC-MS/MS

Targeted metabolomic analysis was used to quantify selected metabolites in 24 h CM from different bacterial species. Samples were extracted as described above and derivatized using methoxyamine hydrochloride and N-tert-butyldimethylsilyl-N-methyltrifluoroacetamide (MTBSTFA)^54^. Metabolites were analyzed by GC-MS/MS (TQ8040, Shimadzu) using a Zebron ZB-5ms column in MRM mode with the Shimadzu Smart Metabolite Database. Data were processed using LabSolutions Insight (Shimadzu).

### Targeted metabolomics analysis of murine samples

Targeted metabolomic analysis of plasma, liver, cecal content, and stool was performed by GC-MS/MS in MRM mode using isotopically labeled internal standards for absolute quantification as described previously^54^. As 2-HB was not included in the original method, MRM transitions and collision energies were optimized using chemical standards and 2-Hydroxyisobutyric acid-^13^C_4_ as internal standard. Chemical standard was injected eight times while the collision energy (CE) of Q2 was ramped from 3 to 45 eV to identify specific MS/MS fragments and the CE giving their highest abundance. The optimized MRM parameters were managed in the Smart Database (GCMSsolution Ver. 4.22) and combined with the respective retention time into the final GC-MS/MS method. A second transition was included as a confirmation ion to improve peak identification in case of peak splitting or retention time shifts. For the unlabeled compound, the transitions were m/z 247.0 > 147.1 (CE 9 eV) and m/z 275.0 > 147.1 (CE 15 eV). For the ^13^C_4_-labeled internal standard (CAS 1313734-75-6), the transitions were m/z 250.0 > 147.1 (CE 9 eV) and m/z 278.0 > 147.1 (CE 15 eV).

### Seahorse Mito stress test and glycolytic rate assay

Cells were seeded in Seahorse XF microplates (1 × 10⁴ cells/well), allowed to adhere overnight, and treated with 2-HB (Sigma-Aldrich, 220116) for 24 h. Before analysis, cells were incubated for 45-60 min at 37°C without CO₂ in Seahorse XF assay medium containing 10 mM glucose, 1 mM pyruvate, and 2 mM glutamine (pH 7.4). Oxygen consumption rate and extracellular acidification rate were measured using a Seahorse XF Analyzer (Agilent Technologies). The Mito Stress Test comprised sequential injections of oligomycin (0.6 µM), FCCP (0.25 µM), and rotenone/antimycin A (0.25 µM). For the Glycolytic Rate Assay, rotenone/antimycin A (0.25 µM) and 2-deoxy-D-glucose (50 mM) were sequentially injected. Mitochondrial respiration parameters and glycolytic proton efflux rate were calculated from oxygen consumption and extracellular acidification rates and normalized to total protein content determined by BCA assay.

### Transwell migration assay

Cell migration was assessed using 8-µm-pore transwell inserts (24-well; Corning). Cells (3 × 10⁴) were seeded in 200 µL serum-free medium into the apical compartment, while the basal compartment contained medium supplemented with 10% FBS and the indicated metabolites or control conditions. After 48 h, non-migrated cells were removed, and migrated cells were fixed with 4% paraformaldehyde and stained with 0.1% crystal violet. Migrated cells were imaged at 10× magnification and quantified using ImageJ (NIH) in multiple random fields per insert. Data were expressed as the mean number of migrated cells per field.

### Glutathione (GSH) assay

Cellular glutathione levels were measured using the GSH-Glo™ Glutathione Assay (Promega) according to the manufacturer’s instructions. 5,000 cells per well were seeded in 96-well plates and allowed to adhere overnight. Cells were treated with the indicated metabolites for 3 h prior to analysis. Luminescence was recorded using a plate reader according to the manufacturer’s protocol. Following measurement, protein content per well was determined using a BCA assay. Glutathione levels were normalized to total protein content.

### Quantitative Real-Time PCR (qPCR)

Gene expression was analyzed by quantitative PCR. Total RNA was isolated using the High Pure RNA Isolation Kit (Roche), and 500-1000 ng RNA were reverse-transcribed using the RevertAid First Strand cDNA Synthesis Kit (Thermo Scientific) according to the manufacturers’ instructions. Quantitative PCR was performed using SYBR Green-based detection on Bio-Rad or Applied Biosystems real-time PCR systems with gene-specific primers (400 nM; Table S1). Reactions were performed in technical duplicates for 40 cycles at an annealing/extension temperature of 60°C, and amplification specificity was confirmed by melting curve analysis. Gene expression was normalized to β2M or TBP and calculated using the 2⁻ΔCq method.

### Immunoblotting

Following 3 or 24 h of stimulation, cytosolic and nuclear protein fractions were obtained by sequential hypotonic lysis and high-salt extraction as previously described^55^ in the presence of protease and phosphatase inhibitors. Protein concentrations were determined by BCA assay, and 10-20 µg protein per sample were separated on 4-20% Tris-glycine gels and transferred to nitrocellulose membranes. Membranes were blocked and incubated with primary antibodies overnight at 4°C, followed by HRP-conjugated secondary antibodies (Table S2). Signals were detected by enhanced chemiluminescence and imaged using chemiluminescence imaging systems from Intas Science Imaging or Bio-Rad Laboratories.

### Germfree and gnotobiotic mouse model of liver metastasis

Germ-free C57BL/6J mice were bred and maintained in sterile flexible film isolators at the M3 Germfree facility, M3 Research Center, University of Tübingen under controlled temperature and light conditions with sterilized food, water, and bedding. Mice of both sexes (8-12 weeks) were randomly assigned to experimental groups. Mice received 2-HB (25 mg/kg body weight) or water by daily oral gavage starting 7 days before tumor-cell injection. For colonization experiments, germ-free mice were mono-colonized with Fn ATCC 25586 or NTBF ATCC 25285 by oral gavage (1 × 10⁸ CFU). Seven days later, mice were anesthetized with isoflurane and 5 x 10⁴ MC38 cells were injected intrasplenically as previously described^56^. Mice were sacrificed 15 days after tumor-cell injection, and hepatic metastatic nodules were counted macroscopically. Liver, proximal colon, cecal content, stool, and plasma were collected for downstream analyses. Bacterial colonization and germ-free status were assessed by aerobic and anaerobic culture of fecal samples with bacterial identity confirmed by MALDI-TOF mass spectrometry. All animal experiments were conducted in accordance with federal guidelines and were approved by the local authority (RP Tübingen, Germany (protocol number: M 26/24 G)).

### Histology and immunohistochemistry

Liver, spleen, colon, and cecum tissues were collected at the experimental endpoint, fixed in 4% PFA (Histofix) for 24 h at room temperature, and subsequently stored in 70% ethanol until further processing. Tissues were embedded in paraffin and sectioned and stained with hematoxylin and eosin (H&E) or immunohistochemical staining for CD3⁺ T cells and digitized by the HistoCore facility (M3 Research Center, Tübingen). Digital whole-slide images were analyzed using QuPath and ImageJ/Fiji.

### RNAscope in situ hybridization

RNAscope in situ hybridization was performed on FFPE liver sections using the RNAscope 2.5 HD Detection Reagent-RED assay (Advanced Cell Diagnostics, Bio-Techne) according to the manufacturer’s instructions. Following standard pretreatment, sections were hybridized with a probe targeting murine ATF3 (Mm-Atf3, Cat. No. 426899) for 2 h at 40°C, followed by signal amplification and Fast RED detection. Sections were counterstained with hematoxylin and analyzed by bright-field microscopy. Mouse Ppib and bacterial DapB probes were used as positive and negative controls, respectively, on mouse 3T3 cell pellet sections.

### Data analysis and statistical methods

Statistical analyses were performed using GraphPad Prism 10.4.1 (GraphPad Software) or R (v4.5.3). Data are presented as mean ± SEM unless otherwise indicated. Two-group comparisons used paired or unpaired two-tailed Student’s t-tests, as appropriate; multiple-group comparisons used one-way ANOVA with Dunnett’s multiple-comparisons test. Gene expression scores were compared using linear models, and their associations with bacterial abundance using Pearson’s correlation. Statistical tests and sample sizes are specified in the figure legends. P<0.05 was considered statistically significant.

## Results

### *Fusobacterium* abundance is associated with Nrf2- and ATF3-related stress-response programs in human CRC

To investigate the relationship between *Fusobacterium* abundance and Nrf2- and ATF3-associated stress-response programs in human CRC, we compared tumor tissue microbial abundances with host gene expression profiles in cancer tissues from the TCGA COREAD dataset. *Fusobacterium* abundance was significantly higher in primary CRC than in adjacent non-tumor tissue (Fig. 1A). We next examined Nrf2- and ATF3-associated stress-response programs using focused, literature-guided transcriptional signatures comprising genes previously linked to the respective stress responses in tumor-relevant contexts (Table 1). Both signatures were significantly elevated in primary CRC compared with adjacent tissue (Fig. 1B). Consistent with these observations, *Fusobacterium*-positive tumor samples showed higher ATF3-associated stress-response and Nrf2-responsive signature scores than *Fusobacterium*-negative samples (Fig. 1C). When stratified by tissue compartment, *Fusobacterium* abundance was significantly positively correlated with both the ATF3-associated stress-response signature and the Nrf2-responsive signature within primary tumors. In adjacent tissue, the correlation with the ATF3-associated signature was also positive but did not reach statistical significance in the smaller sample set, whereas no significant correlation with the Nrf2-responsive signature was observed (Fig. 1D).

**Figure 1:**
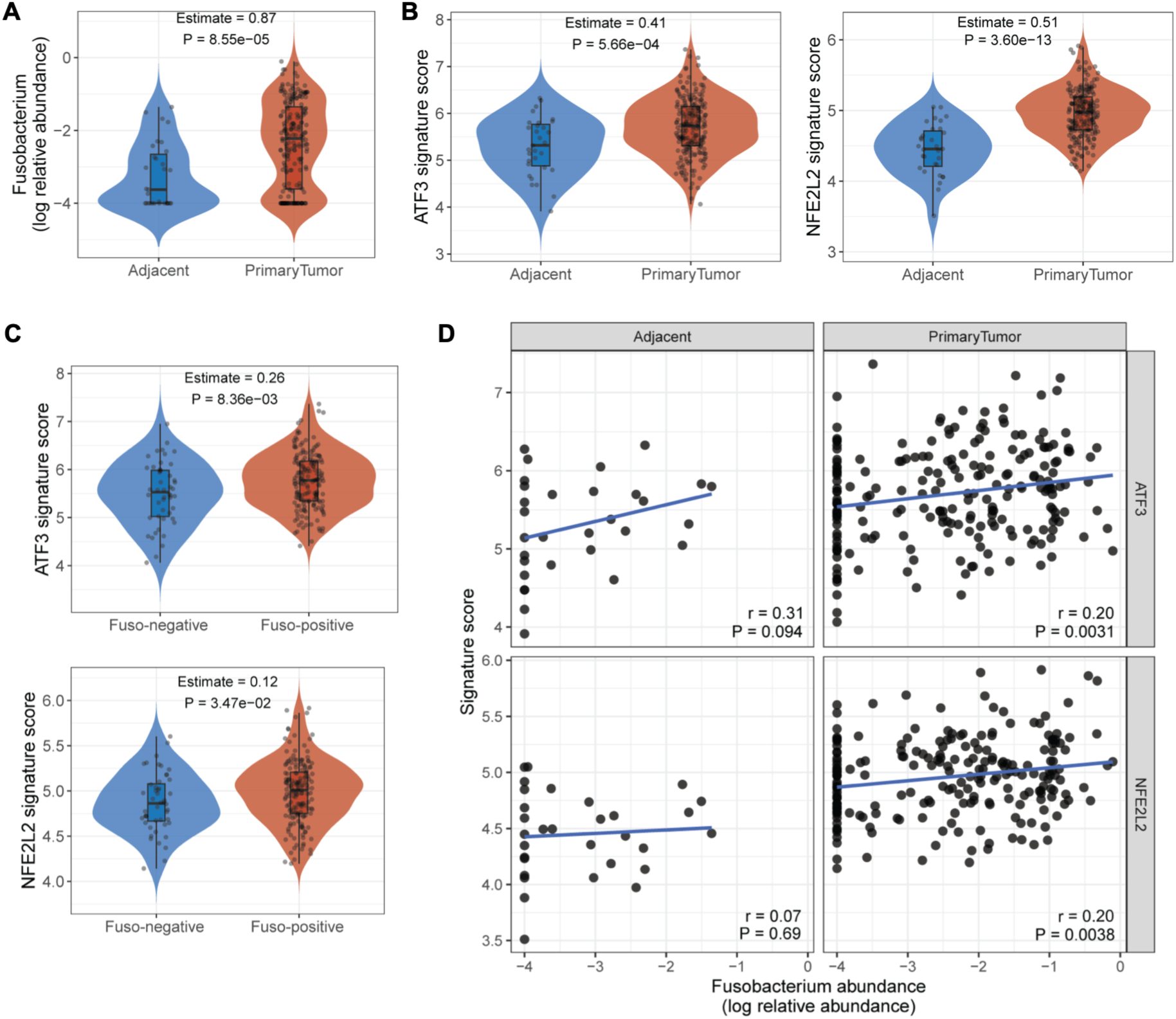
Transcriptomic analysis of Nrf2- and ATF3-associated stress responses in relation to *Fusobacterium* species abundance in human CRC. A) Log relative abundance of *Fusobacterium* in primary colorectal tumors and adjacent tissue from TCGA. B) Literature-guided ATF3-associated stress-response and Nrf2-responsive signature scores in primary colorectal tumors and adjacent tissue. C) ATF3-associated stress-response and Nrf2-responsive signature scores in *Fusobacterium* (Fuso)-negative and -positive primary tumor samples. D) Association between *Fusobacterium* relative abundance and ATF3-associated stress-response or Nrf2-responsive signature scores, stratified by tissue compartment. Correlations were assessed using Pearson’s correlation analysis; Pearson’s r and corresponding P values are indicated in the respective panels. A-C) Statistical comparisons were performed using a linear model. Exact P values and effect estimates are indicated in the respective panels.

To assess ATF3 and Nrf2 transcriptional activity independently of the literature-guided gene sets, we additionally performed regulon-based transcription-factor activity inference. Inferred ATF3 activity was increased in primary tumors, whereas inferred NFE2L2 activity was decreased compared with adjacent tissue (Fig. S1A). *Fusobacterium* abundance within primary tumor samples showed only modest associations with inferred ATF3 or NFE2L2 activity, failing our significance threshold (Fig. S1B).

### Identification of a bacterial compound mediating Fn-induced ATF3 stress signaling

Based on the association between *Fusobacterium* abundance and Nrf2- and ATF3-associated stress-response signatures in human CRC, we next sought to investigate this relationship experimentally. We focused on Fn, the species most clearly associated with CRC among members of the *Fusobacterium genus*^57^ and examined whether Fn-derived factors could engage these stress-response programs in CRC cells. To systematically investigate the molecular mechanisms by which Fn modulates the Nrf2-ATF3 signaling axis in CRC, we adapted a previously published intestinal organoid-anaerobic bacteria co-culture model (iHACS)^53^ to CRC cell lines (Fig. 2A). Confocal z-stack imaging demonstrated bacterial adhesion to and invasion of CRC cells during co-culture, while recovery on agar plates confirmed bacterial viability (Fig. S2A-B).

**Figure 2:**
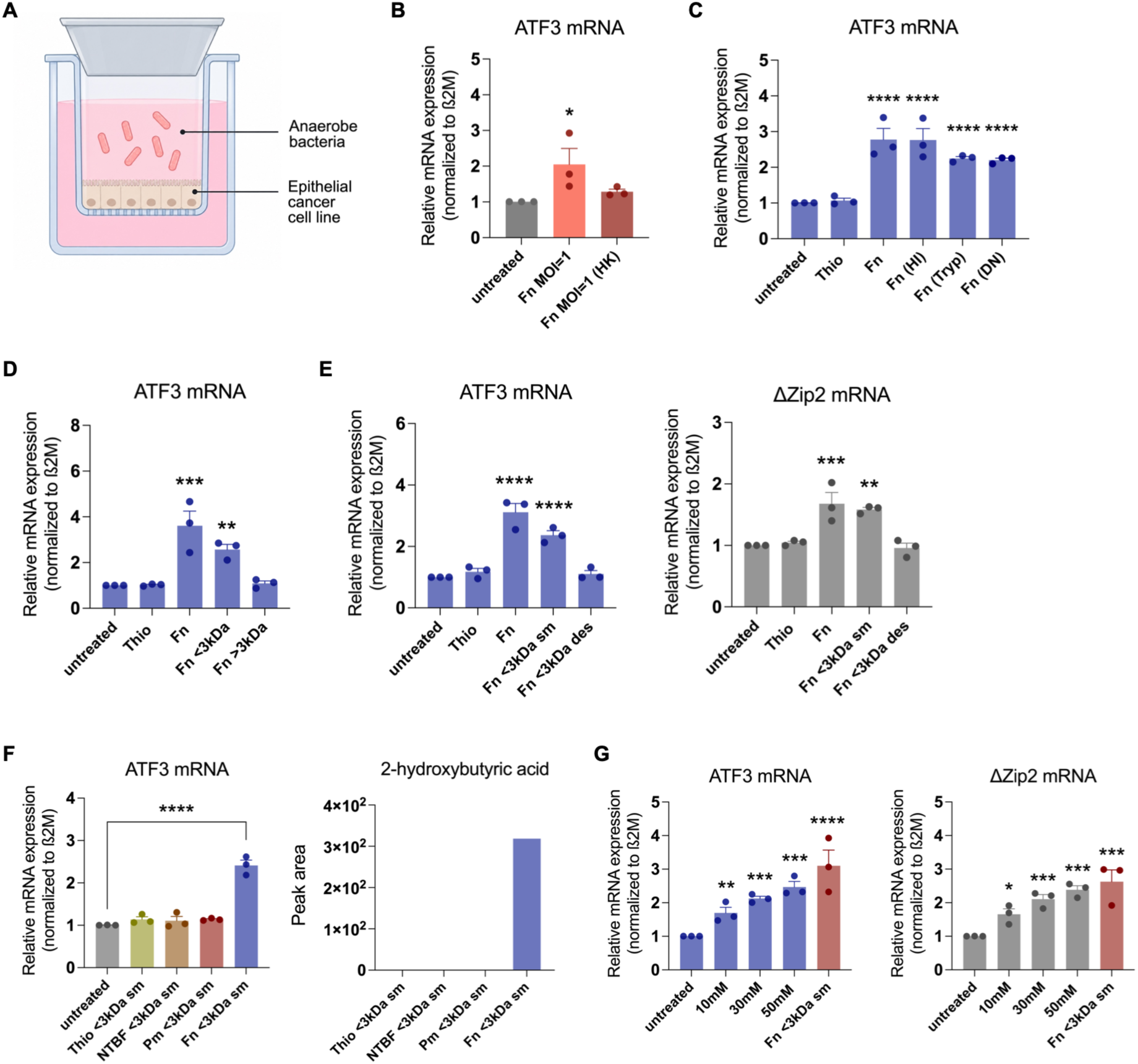
Bioactivity-guided workflow identifies a Fn-derived metabolite that induces ATF3 expression in CRC cells. A) Schematic illustration of the anaerobic coculture system. CRC cells were seeded onto the membrane of transwell inserts and cocultured with anaerobic bacteria added to the insert. The insert was sealed with a butyl rubber plug to establish an anaerobic microenvironment for bacterial growth, while the epithelial cells remained supported by culture medium in the lower compartment, allowing continuous nutrient and oxygen supply through the porous transwell membrane. Created with biorender.com. B) Relative ATF3 mRNA expression in HCT116 following direct coculture with viable Fn (Fn MOI = 1) or heat-killed Fn (Fn MOI = 1 (HK)) for 24 h. C) Relative ATF3 mRNA expression following treatment with Fn CM (Fn), heat-inactivated CM (Fn (HI)), CM pretreated with trypsin (Fn (Tryp)) or DNase I (Fn (DN)). D) qRT-PCR analysis of ATF3 expression in HCT116 following treatment with unfractionated Fn-CM (Fn) or the corresponding fractions containing molecules >3 kDa (Fn>3kDa) or <3 kDa (Fn<3kDa), generated by molecular weight-based ultrafiltration. E) qRT-PCR analysis of ATF3 and ΔZip2 expression in HCT116 following treatment the desalted fraction (Fn <3kDa des), or the small-molecule fraction (Fn<3kDa sm). F) ATF3 expression following treatment with small-molecule fractions from Fn, Bacteroides fragilis (NTBF)-, or Parvimonas micra (Pm)-CM and GC-MS-based analysis of 2-HB abundance in the corresponding fractions. G) qRT-PCR analysis of ATF3 and ΔZip2 expression in HCT116 following treatment with sodium 2-HB at the indicated concentrations. B-G) Gene expression was normalized to ß2M. Data are presented as mean ± SEM from three independent biological experiments. Statistical significance was determined by one-way ANOVA followed by Dunnett’s multiple comparisons test. *p < 0.05, **p < 0.01, ***p < 0.001, ****p < 0.0001.

Using this modified coculture system, we first compared stimulation with viable and heat-killed Fn to assess whether bacterial viability is required for induction of ATF3 gene in HCT116 CRC cells. Viable Fn induced an increase in ATF3 expression, whereas heat-killed bacteria failed to elicit this response (Fig. 2B).

We next determined whether activation of ATF3 required direct bacteria-host cell contact or could instead be mediated by soluble factors released by viable Fn. To address this question, HCT116 cells were exposed to cell-free conditioned medium (CM) derived from viable Fn cultures. CM induced ATF3 expression comparably to viable bacteria, indicating that direct bacteria-host cell contact was not required. Furthermore, neither heat inactivation, trypsin digestion, nor DNase treatment of CM diminished this activity, suggesting that the responsible factor is heat-stable and unlikely to consist of proteins or extracellular nucleic acids (Fig. 2C). To identify the bioactive factor responsible for induction of ATF3, we established a bioactivity-guided fractionation workflow in which CM was fractionated while monitoring gene activation via qRT-PCR (Fig. S3). As an initial step, CM was screened using ultrafiltration membranes with different molecular-weight cutoffs, with ATF3-inducing activity consistently retained in the corresponding low-molecular-weight filtrates. At the lowest cutoff tested, bioactivity was retained in the <3-kDa filtrate but not in the >3-kDa retentate (Fig. 2D), indicating that the active component was of low molecular weight.

To further characterize the bioactive component within the <3-kDa fraction, we subjected the filtrate to an additional desalting-based fractionation step. ATF3-inducing activity was absent from the initial flow-through but recovered in the fraction subsequently eluted from the column with PBS, further supporting a small-molecule origin of the bioactivity. Having localized the bioactivity to this fraction, we next characterized the resulting ATF3 response. As Nrf2 has been reported to regulate alternative promoter usage at the ATF3 locus, generating the pro-tumorigenic ΔZip2 isoform^19, 20^, we assessed expression of both ATF3 and ΔZip2 by qRT-PCR (Fig. 2E).

Next, to determine whether ATF3-inducing activity was a common feature of bacterial CM, we screened CM from additional Gram-positive and Gram-negative commensal species for their ability to induce ATF3 expression in HCT116 cells. Based on this initial screening, one Gram-positive and one Gram-negative species whose CM did not induce ATF3 were selected as negative comparators and subjected to the same fractionation workflow as Fn (Fig. 2F).

Collectively, these functional fractionation experiments indicated that the Fn-associated bioactivity resided in a low-molecular-weight fraction. We therefore subjected the bioactive Fn fraction and corresponding non-bioactive fractions from the selected bacterial comparators to comparative semi-targeted GC-MS-based metabolite profiling. To prioritize candidates for subsequent functional validation, metabolite profiles of the bioactive Fn fraction were compared with the corresponding non-bioactive fractions from the selected bacterial comparators. Candidate metabolites were prioritized based on detection in the Fn fraction and absence from both comparator fractions. Using this criterion, 2-hydroxybutyric acid (2-HB) was the only metabolite detected exclusively in the bioactive Fn fraction and was therefore selected for subsequent functional validation (Fig. 2F).

To validate 2-HB as the bioactive metabolite, HCT116 cells were treated with commercially available sodium 2-HB (Sigma-Aldrich, 220116). 2-HB treatment recapitulated the Fn-induced transcriptional response by inducing both ATF3 and ΔZip2 expression in a dose-dependent manner (Fig. 2G). To further support the specificity of the identified metabolite, the structurally related bacterial metabolite 3-HB, was evaluated under identical conditions but failed to induce ATF3 (Fig. S4A).

### 2-HB induces tumor-associated stress signaling and increases carcinogenic features in CRC cells in vitro

Nrf2-dependent regulation of ATF3 has been implicated in tumor-associated stress responses, and our transcriptomic analyses further linked both Nrf2- and ATF3-associated stress-response programs to *Fusobacterium* abundance in CRC. We therefore asked whether the 2-HB-induced ATF3 response identified during metabolite discovery was accompanied by changes in Nrf2 protein abundance and cellular redox homeostasis. 2-HB treatment significantly reduced cellular GSH levels, with a similar reduction observed following treatment with the Nrf2 activator tBHQ (Fig. 3A). 2-HB also increased Nrf2 and ATF3 protein levels in nuclear extracts of HCT116 cells (Fig. 3B).

**Figure 3:**
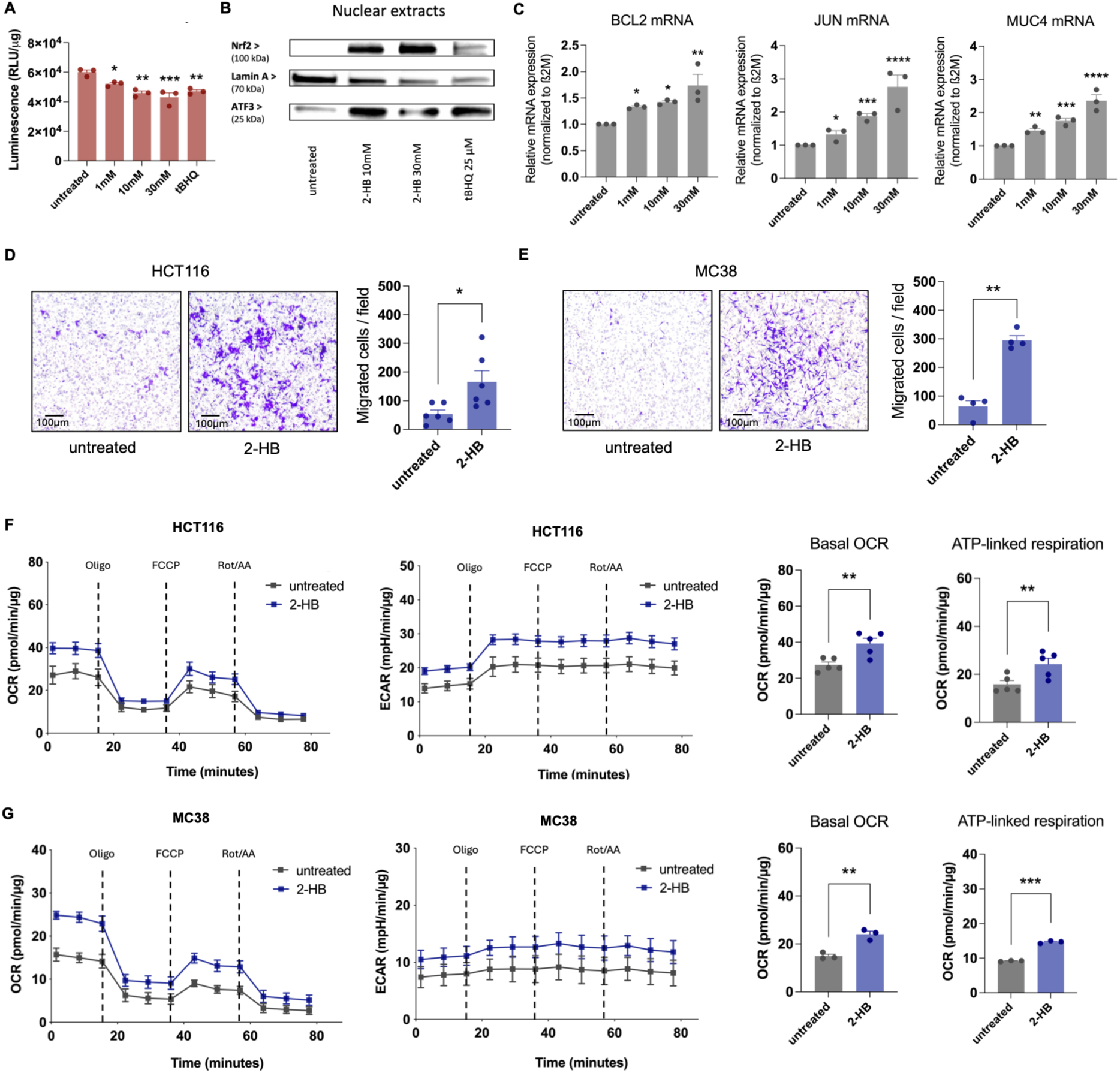
2-HB promotes stress responses, migration, and mitochondrial respiration in CRC cells. A) Cellular glutathione levels in HCT116 cells following treatment with 2-HB or the established Nrf2 activator tBHQ (50μM), assessed using the GSH-Glo assay. Luminescence was normalized to total protein content. B) Representative Western blot analysis of Nrf2 and ATF3 protein expression in nuclear fractions of HCT116 cells following 2-HB treatment. Lamin A served as nuclear loading control. C) Relative mRNA expression of JUN, BCL2, and MUC4 in HCT116 cells following 2-HB treatment, determined by qPCR and normalized to B2M. D, E) Transwell migration of HCT116 and MC38 cells toward 2-HB (30mM) or control conditions. Migrated cells were stained with crystal violet and quantified using ImageJ. Data are expressed as the number of migrated cells per field. F, G) Mitochondrial respiration of HCT116 and MC38 cells following 2-HB (1mM) treatment, assessed using the Seahorse XF Mito Stress test. Basal oxygen consumption rate (OCR) and ATP-linked respiration are shown. Data are presented as mean ± SEM. Statistical significance was determined by one-way ANOVA followed by Dunnett’s multiple-comparisons test for (A, C) and paired two-tailed Student’s t-test for (D-G). *p <0.05, **p <0.01, ***p <0.001, ****p <0.0001.

To determine whether the transcriptional response to 2-HB extended beyond ATF3 induction, we assessed the expression of JUN, BCL2, and MUC4 genes and found 2-HB to increase the expression of these genes that are associated with stress-responsive signaling and tumor-promoting phenotypes, including cell survival and malignant progression (Fig. 3C). We next investigated whether 2-HB affected tumor-associated cellular phenotypes. In transwell assays, 2-HB increased migration of both HCT116 and MC38 cells (Fig. 3D, E). This effect was not accompanied by detectable changes in clonogenic growth, cell number, or metabolic viability, as assessed by colony formation, CyQUANT Direct, and MTT assays, respectively (Fig. S4B-D).

As metabolic adaptation can support tumor-cell migration and metastatic progression^58–60^, we next asked whether the increased migratory phenotype induced by 2-HB was accompanied by changes in mitochondrial respiration. Seahorse Mito Stress analysis revealed that 2-HB significantly increased basal oxygen consumption and ATP-linked respiration in both HCT116 and MC38 cells (Fig. 3F, G). In contrast, glycolytic rate analysis revealed no detectable differences following 2-HB treatment in either cell line (Fig. S4E). Together, these findings indicate that 2-HB induces a cellular stress response accompanied by enhanced migratory capacity and mitochondrial respiration without detectable increases in proliferation or glycolytic activity.

### Fn colonization and oral 2-HB supplementation in mice promotes liver metastasis

To determine whether the pro-migratory effects observed in the transwell assay translate to increased metastatic burden in vivo, we employed a murine intrasplenic MC38 tumor cell injection model to assess the effects of 2-HB and bacterial colonization on hepatic metastasis (Fig. 4A). Germ-free C57BL/6 mice were colonized with Fn or NTBF as a commensal control strain seven days prior to tumor cell injection, while a separate cohort received daily oral 2-HB gavage or sterile water as control. NTBF was chosen as a Gram-negative commensal control because its CM neither induced ATF3 signaling nor contained detectable 2-HB in our in vitro screening. As our primary objective was to detect a potential increase in hepatic metastatic burden induced by Fn or 2-HB, rather than to generate extensive metastatic disease per se, we used a comparatively low MC38 inoculum (5 × 10^4^ cells/mouse) in combination with an early experimental endpoint at day 15. This experimental setting was intended to avoid a high baseline metastatic burden in control animals that could limit the ability to resolve a further treatment-associated increase. 15 days after intrasplenic tumor cell injection, mice were sacrificed and hepatic metastatic burden was assessed.

**Figure 4:**
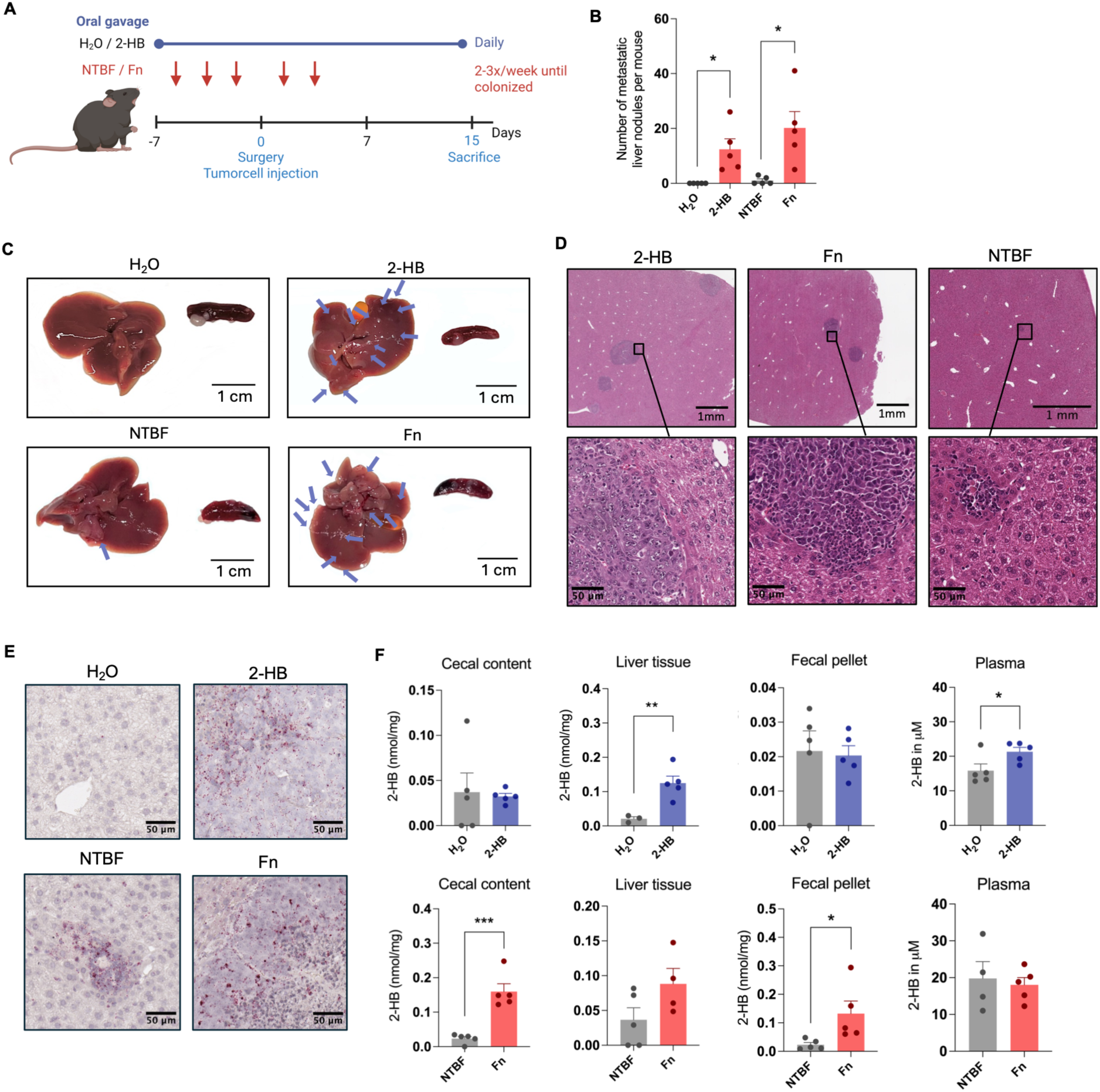
In vivo validation of the pro-metastatic effects of Fn colonization and oral 2-HB supplementation. A) Schematic overview of the experimental design. Germ-free mice were orally gavaged with Fn or NTBF on three occasions beginning 7 days prior to intrasplenic tumor cell injection (day 0), followed by three additional gavages during the first postoperative week to establish stable bacterial colonization. Colonization was confirmed by culture of fecal pellets collected several days after bacterial administration. In a separate cohort, mice received daily oral sodium 2-HB or water (vehicle control) starting 7 days before MC38 tumor cell injection and continuing daily until sacrifice. B) Quantification of macroscopically visible metastatic nodules in the liver at the experimental endpoint. Each data point represents one animal. C) Representative macroscopic images of livers and spleens from the indicated experimental groups. Blue arrows indicate regions containing metastatic lesions. D) Representative hematoxylin and eosin (H&E)-stained liver sections from the indicated experimental groups. E) Representative RNAscope images of ATF3 expression in liver sections from the indicated experimental groups. ATF3 transcripts were detected using Fast RED with hematoxylin counterstaining. F) Targeted metabolite analysis of 2-HB abundance in cecal contents, stool, liver tissue, and plasma collected at the experimental endpoint. Samples that did not meet the quality control criteria for metabolomic analysis were excluded, resulting in fewer than five data points for some experimental groups. Data are presented as mean ± SEM. Statistical significance in (B, F) was determined using unpaired two-tailed Student’s t-tests for the predefined comparisons of Fn vs. NTBF and 2-HB vs. water. *p <0.05, ***p <0.001.

Macroscopic examination of the liver revealed a significant increase in visible hepatic metastases in both Fn-colonized and 2-HB-treated mice compared with the respective control groups (Fig. 4B, C). Water-control germ-free mice remained free of macroscopic liver metastases, whereas NTBF-colonized animals developed only occasional metastatic lesions in two out of five animals.

Histological examination confirmed the presence of intraparenchymal liver metastases in Fn-colonized and 2-HB-treated mice, while a micrometastatic lesion was also identified in a NTBF-colonized animal (Fig. 4D). CD3⁺ T cells were detectable within metastatic lesions across the experimental groups (Fig. S5A). RNAscope analysis of consecutive liver sections revealed ATF3 expression within metastatic lesions of Fn-colonized and 2-HB-treated mice (Fig. 4E). ATF3 signals were sparse in the surrounding non-tumor liver parenchyma and were also detectable within the micrometastatic lesion identified in a NTBF-colonized animal.

Targeted metabolite analysis at the experimental endpoint revealed significantly higher 2-HB abundance in cecal contents and stool of Fn-colonized mice. Higher levels were also observed in liver and plasma, although these differences did not reach statistical significance. Oral 2-HB administration significantly increased 2-HB abundance in plasma and liver compared with water-treated controls (Fig. 4F).

Colonization with Fn and NTBF was confirmed by culture of fecal samples along with sterility tests in water control and 2-HB treated mice (Fig. S5B). Despite the increased metastatic burden, histological examination revealed no overt alterations in colonic mucosal architecture following 2-HB administration (Fig. S5C). Notably, ATF3 expression was not only increased in livers of 2-HB-treated and Fn-colonized mice, but also in colons as compared with the respective controls (Fig. S5D). To rule out 2-HB effects on adaptive immunity as a confounder of tumor kinetics, we measured CD4+ and CD8+ T cells in spleens but found no differences between 2-HB- and water-treated mice (Fig. S5E).

### Nutrient-dependent and strain-specific 2-HB production by Fn

To investigate how Fn produces 2-HB, we first examined the predicted biosynthetic pathway using KEGG analysis, which identified two candidate enzymes threonine-dehydratase and L-lactate dehydrogenase involved in 2-HB biosynthesis (Fig. 5A). To functionally assess the dependence of 2-HB production on amino acid availability, bacterial thioglycolate medium was desalted using desalting columns (dThio), thereby substantially reducing the concentration of free amino acids while maintaining conditions permissive for bacterial growth. Under nutrient-depleted dThio conditions, Fn-CM induced lower ATF3 expression in HCT116 cells, whereas supplementation with threonine was associated with a stronger ATF3 response (Fig. 5B). Consistent with this observation, metabolomic analysis detected lower 2-HB abundance in Fn cultures under dThio conditions and higher abundance following threonine supplementation, accompanied by the expected differences in threonine abundance.

**Figure 5:**
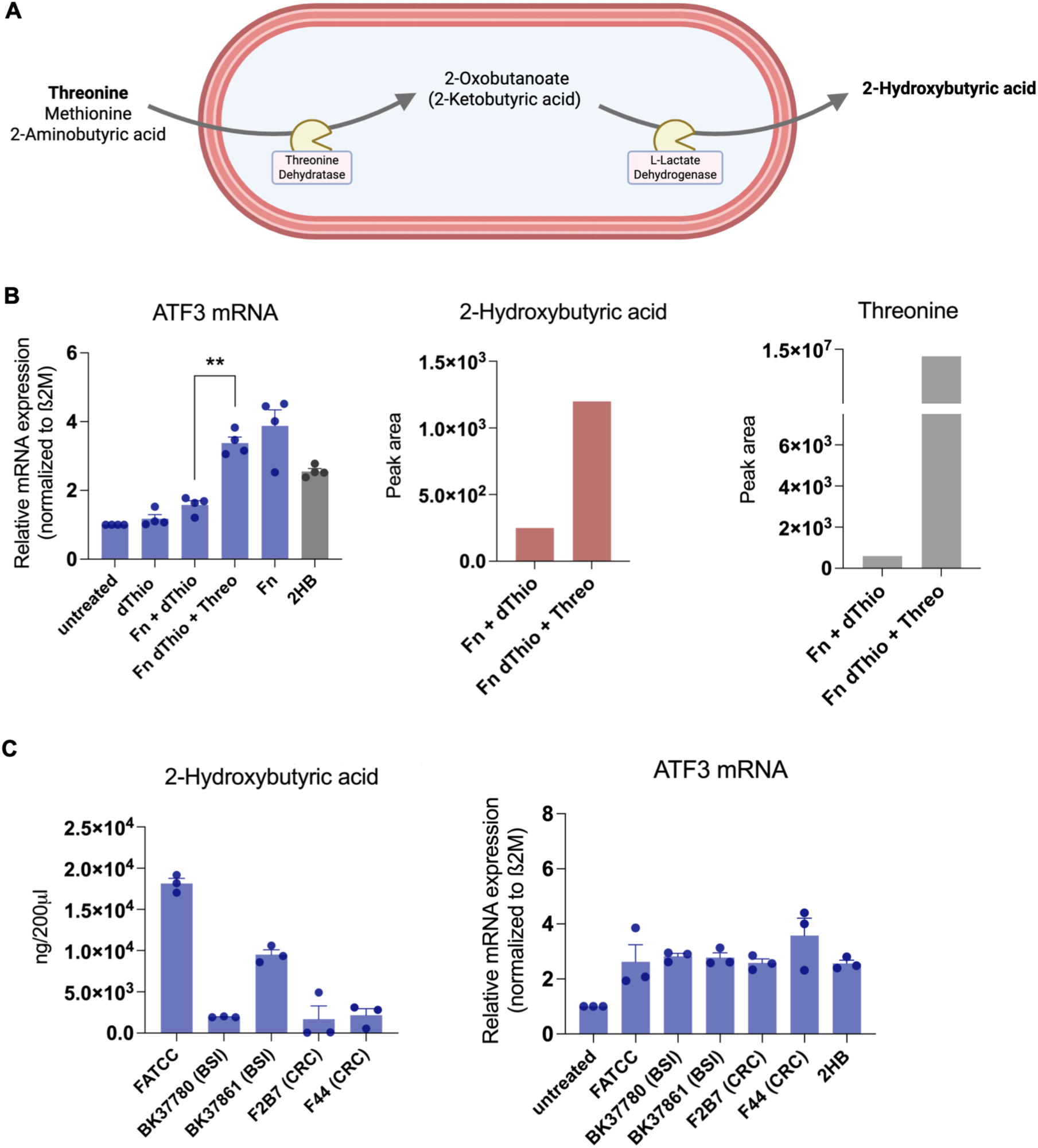
2-HB abundance in Fn cultures varies with nutrient conditions and strain background. A) Schematic representation of the KEGG-annotated metabolic pathway linking threonine metabolism to 2-HB production in Fn. B) Fn was cultured in nutrient-depleted desalted Thio (dThio) with or without threonine supplementation. CM were applied to HCT116 cells, and ATF3 mRNA expression was determined by qPCR. 2-HB and threonine abundance in the corresponding bacterial CM was assessed by metabolomic analysis and is shown as peak area. C) 2-HB abundance in CM from Fn ATCC 25586 (FATCC) and Fn isolates derived from bloodstream infection (BSI) or CRC, harvested at comparable bacterial densities, was determined by metabolomic analysis. HCT116 cells were treated with the respective CM, and ATF3 mRNA expression was determined by qPCR. qPCR data are presented as mean ± SEM and were analyzed by one-way ANOVA followed by Dunnett’s multiple-comparisons test. **p < 0.01.

We next compared 2-HB levels in CM from the Fn reference ATCC 25586 strain and Fn isolates derived from bloodstream infections (BSI) or CRC patient stools. CM was collected after cultures reached a defined optical density to enable comparison across strains. 2-HB levels varied across the Fn strains, with the highest level detected in CM from the reference strain, whereas the measured levels among BSI- and CRC-derived isolates showed no apparent separation according to their clinical origin. Despite this variation in 2-HB abundance, CM from these different Fn strains induced comparable ATF3 expression in HCT116 cells (Fig. 5C).

To assess whether 2-HB generation extended beyond Fn, we analyzed 24 h culture CM from an additional panel of bacterial reference strains. 2-HB was also detected in other *Fusobacterium* and *Peptostreptococcus* species (Fig. S6). As bacterial biomass was not normalized in this screening, 2-HB concentrations were not quantitatively compared across species.

### 2-HB induces distinct transcriptional responses in malignant and non-malignant colorectal in vitro cell models

To determine whether the 2-HB-induced stress response extends across CRC models and is recapitulated in patient-derived organoids, we first assessed ATF3 expression in RKO cells, another human CRC cell line and found markedly increased ATF3 expression upon 2-HB treatment (Fig. 6A). Notably, the robust ATF3 response observed in CRC cells was absent in the non-malignant colonic models examined, with no induction of ATF3 detected in either CCD 841 CoN cells or non-malignant human colonic organoids following 2-HB treatment (Fig. 6B, C). Previous studies have suggested that the tumor-promoting effects of Fn may vary according to the genetic context of CRC, including KRAS genotype^61^. We therefore examined patient-derived CRC organoids with different KRAS genotypes to assess whether the observed response was conserved across distinct tumor-intrinsic contexts. 2-HB significantly increased ATF3 expression in the KRAS wild-type CRC organoid, whereas no significant induction was observed in the KRAS Q61K-mutant organoid (Fig. 6D). In the KRAS G12D-mutant organoid, significant ATF3 induction was observed at the highest 2-HB concentration tested (50 mM) (Fig. 6D). Thus, the magnitude of the ATF3 response varied between individual CRC organoid models. Because ATF3 and JUN are components of the stress-responsive AP-1 transcriptional network and their functional interplay can vary depending on the cellular context, we next assessed JUN expression to determine whether the differential ATF3 responses were accompanied by broader changes in AP-1-associated stress signaling. 2-HB significantly reduced JUN expression in the KRAS wild-type CRC organoid, whereas no significant change was observed in the KRAS Q61K-mutant organoid. In contrast, the KRAS G12D-mutant organoid showed a significant dose-dependent increase in JUN expression (Fig. 6E). Together, these findings show that ATF3 induction was absent in non-malignant colonic models, while patient-derived CRC organoids exhibited heterogeneous transcriptional responses to 2-HB.

**Figure 6:**
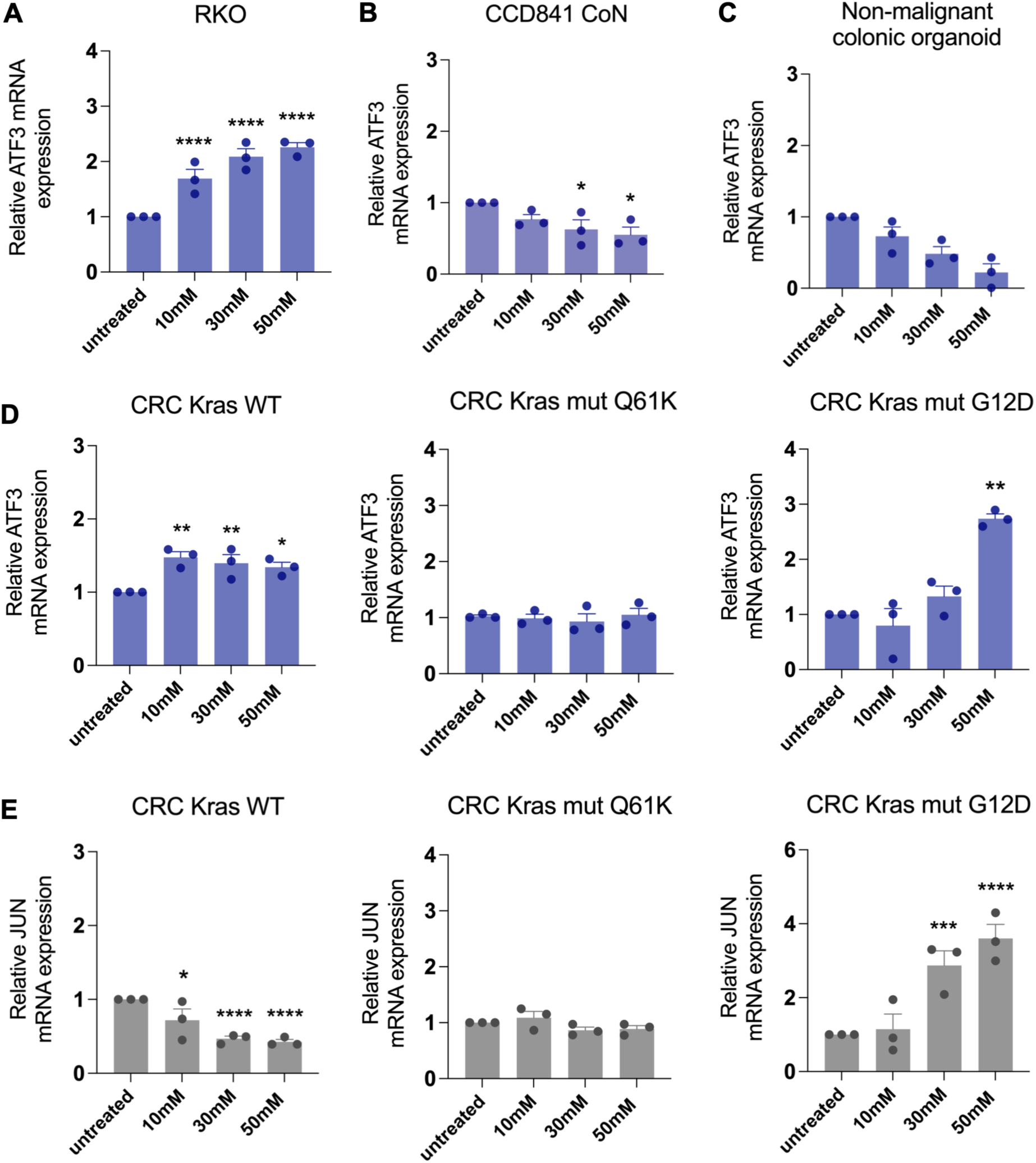
2-HB differentially induces stress-responsive gene expression in malignant and non-malignant colorectal models. A) ATF3 mRNA expression in RKO CRC cells following treatment with the indicated concentrations of 2-HB. B) ATF3 mRNA expression in non-malignant CCD 841 CoN colonic epithelial cells following 2-HB treatment. C) ATF3 mRNA expression in a patient-derived healthy colonic organoid following 2-HB treatment. D) ATF3 mRNA expression in patient-derived CRC organoids with KRAS wild-type (WT), KRAS mutant Q61K, or KRAS mutant G12D genotypes following treatment with the indicated concentrations of 2-HB. E) JUN mRNA expression in the corresponding patient-derived CRC organoids following 2-HB treatment. A-E) Gene expression was determined by qPCR, normalized to β2M, and expressed relative to the respective untreated control. Data are presented as mean ± SEM. Organoid experiments were performed at three independent time points using organoids derived from the respective individual donor. Statistical significance was determined by one-way ANOVA followed by Dunnett’s multiple-comparisons test. *p <0.05, **p <0.01, ***p <0.001, ****p <0.0001.

## Discussion

In the present study, we identify 2-HB as a bacterial metabolite with tumor-modulating activity and link bacterial metabolite exposure to stress-response programs associated with CRC progression and malignant-cell adaptation. Functionally, 2-HB enhanced tumor-cell migration in vitro, while both Fn colonization and 2-HB administration increased hepatic metastatic burden in vivo. Analysis of human CRC transcriptomic data revealed elevated Nrf2- and ATF3-associated stress-response signatures in primary tumors compared with adjacent tissue, with both signatures associated with *Fusobacterium* abundance within primary tumors. Given the context-dependent functions of Nrf2 and ATF3 in cancer, literature-guided signatures were designed to capture tumor-relevant redox and stress-adaptive transcriptional programs without presupposing tumor-promoting or tumor-suppressive functions. Although the observed associations do not establish a causal relationship between *Fusobacterium* and these pathways in human tumors, they provided a rationale to investigate whether CRC-associated bacteria can directly engage stress-response programs in malignant cells.

To study this hypothesis, we developed an activity-guided fractionation workflow using ATF3 induction as a functional readout, which enabled the identification of 2-HB as a candidate Fn-associated bioactive metabolite. 2-HB engaged Nrf2- and ATF3-associated stress responses in CRC cells and induced additional metabolic and phenotypic changes, including increased expression of tumor-associated stress-response genes, enhanced migratory capacity, and increased mitochondrial respiration. Notably, 2-HB increased basal and ATP-linked respiration without detectable changes in glycolytic activity, suggesting a preferential effect on mitochondrial energy metabolism. These findings are consistent with the concept of mitochondrial oxidative metabolism supporting tumor-cell adaptation during invasion and metastatic progression^62–66^.

Interestingly, a recent study identified the same metabolite DAHB (D-alpha-hydroxybutyrate; synonyme: 2-HB) as a signaling metabolite capable of enhancing mitochondrial oxidative phosphorylation in activated CD8⁺ T cells^67^. Rather than serving as a direct mitochondrial substrate, DAHB promoted mitochondrial ATP production through metabolic adaptations involving increased fatty-acid oxidation. Our observation that 2-HB enhances mitochondrial respiration in CRC cells in a similar manner suggests that its capacity to modulate cellular bioenergetics extends beyond immune cells. Additionally, the functional consequences of 2-HB exposure are likely cell type- and context-dependent: in the aforementioned publication, 2-HB impacted CD8⁺ T-cell effector differentiation and antitumor activity^67^, but our findings propose tumor-promoting phenotypes in CRC. These observations are not necessarily contradictory but rather illustrate how the biological consequences of microbiota-derived metabolites can differ across immune and malignant cellular compartments^24^.

In the context of CRC, we observed a clear and significant tumor-promoting phenotype in vitro. We therefore examined whether Fn colonization and 2-HB exposure also influenced hepatic metastasis formation in vivo. Bacterial colonization or oral 2-HB supplementation was established in mice prior to intrasplenic tumor-cell injection, thereby exposing the host to bacterial or metabolite-derived signals before hematogenous dissemination of tumor cells. This design allowed us to assess their effects on hepatic metastasis formation rather than primary tumor initiation. Both Fn colonization and oral 2-HB supplementation significantly increased hepatic metastatic burden. CD3+ T cells were detectable in all metastatic lesions, suggesting that differences in metastatic burden were not simply associated with the presence or absence of T-cell infiltration. Targeted metabolite profiling further revealed significantly increased 2-HB abundance in intestinal samples of Fn-colonized mice, with additional differences observed across extraintestinal compartments. RNAscope analysis localized ATF3 expression predominantly in metastatic lesions, consistent with previous observations in human CRC liver metastases^68^. However, ATF3 was also detected in micrometastatic lesions of NTBF-colonized mice, supporting its role as a broader stress-responsive factor rather than a Fn-specific marker. Interestingly, the tissue and circulating 2-HB levels differed between Fn colonization and direct 2-HB administration groups. Fn colonization was associated predominantly with increased 2-HB abundance in intestinal samples, whereas exogenous 2-HB administration resulted in significantly increased abundance in plasma and liver tissue. These distinct patterns may reflect differences in metabolite production, exposure, host absorption and clearance. This pattern was also noticed in differences regarding ATF3 expression – significantly upregulated in colons after Fn colonization, but only slight overexpression through 2-HB oral treatments. Notably, repeated 2-HB administration did not cause major alterations of the colonic mucosa architecture, or major changes in splenic CD4+ and CD8+ T-cell populations. Collectively, the increased metastatic burden occurred in the absence of detectable intestinal tissue damage or major alterations in systemic T-cell populations.

Our findings further indicate that 2-HB production by Fn is influenced by both nutrient availability and strain background. Threonine supplementation was associated with increased 2-HB abundance and stronger ATF3-inducing activity of Fn-CM, linking bacterial metabolic conditions to the observed tumor-cell response. 2-HB abundance also varied between Fn strains and isolates. Despite these variations, CM from the individual strains induced comparable ATF3 responses, indicating that ATF3 induction by unfractionated Fn-CM does not simply reflect 2-HB abundance. Given the complex composition of bacterial CM, other bacterial-derived factors may contribute to or modulate the ATF3 response alongside 2-HB. Beyond Fn, 2-HB was detected in 24 h culture supernatants from some additional bacterial species, including *Peptostreptococcus*^69, 70^ and other *Fusobacterium* species, indicating that the capacity to generate 2-HB is not restricted to Fn. This is consistent with previous culture-based and genome-informed analyses identifying 2-HB production across multiple intestinal bacterial species, including Fn and *Peptostreptococcus anaerobius*^71^. Mechanistically, 2-ketobutyrate may represent an intermediate linking amino-acid metabolism to 2-HB formation, and Fn D-lactate dehydrogenase has been shown to efficiently utilize 2-ketobutyrate^72^. Notably, substrate specificity differs among bacterial D-lactate dehydrogenases, indicating that the presence of homologous enzymes alone may not reliably predict 2-HB production. Together, these observations suggest that microbial 2-HB production is context dependent and may extend to multiple CRC-associated members of the intestinal microbiota. However, as the cross-species analysis was based on 24-h culture supernatants without normalization to bacterial biomass, it does not permit quantitative comparison of species-specific production capacity. More comprehensive analyses across a broader range of bacterial species and strains will be required to define the taxonomic distribution of microbial 2-HB production.

An additional aspect emerging from our study is the context dependency of the cellular response to 2-HB. It induced ATF3 expression across CRC cell lines, whereas no comparable response was observed in non-malignant colonic epithelial cells and colonic organoids. Patient-derived CRC organoids likewise displayed heterogeneous ATF3 and JUN responses to 2-HB across models with different KRAS genotypes. Notably, ATF3 induction was not consistently accompanied by increased JUN expression, suggesting that these stress-responsive transcriptional responses are not uniformly coordinated across CRC models. Together, these findings suggest that responsiveness to 2-HB is influenced by cellular and genetic context. This is consistent with emerging evidence that the effects of Fn in CRC can be shaped by the somatic genetic background of tumor cells, including KRAS p.G12D^61^. Further studies across larger panels of patient-derived models, ideally complemented by isogenic approaches, will be required to determine whether KRAS genotype contributes directly to these differential responses and to identify additional molecular features that determine sensitivity to 2-HB.

In summary, these data highlight 2-HB as a novel, Fn-associated bioactive metabolite that engages tumor-cell stress responses and promotes phenotypes associated with CRC progression. By linking bacterial metabolic activity to mitochondrial respiration, tumor-cell migration, and hepatic metastatic outgrowth, our study highlights microbial metabolism as a functional component of tumor-microbiota interactions. Our findings also suggest that the biological consequences of these interactions are shaped not only by the presence of specific bacteria and even strains, but also by their metabolic activity, the local nutrient environment and the cellular context.

## Acknowledgements

We thank Prof. Dr. Kenya Honda and Dr. Koji Atarashi (RIKEN Center for Integrative Medical Sciences, Yokohama, Japan) for providing Fn strains isolated from patients with CRC, and Dr. Matthias Marschal for providing access and assistance to the MALDI-TOF instrument in Tübingen for identification of bacterial colonies. We also thank Isa-Maria Klink and Dr. Frank Pianka for their assistance with the in vivo model.

This research was supported by the Functional Diagnostics Unit (FDU), a research infrastructure of the National Center for Tumor Diseases (NCT) Dresden, and the Surgical Research Laboratory, Dept. of Visceral, Thoracic and Vascular Surgery, Medical Faculty, Technical University Dresden.

## Declaration of Interest Statement

The authors declare no competing interests.

## CRediT Authorship Contributions

**My-Lan Pianka, MD** (Conceptualization: Lead; Data curation: Lead; Funding acquisition: Equal; Investigation: Lead; Methodology: Lead; Project administration: Lead; Validation: Lead; Visualization: Lead; Formal analysis: Lead; Writing – original draft: Lead; Writing – review & editing: Lead)

Xuelei Zhang (Data curation: Supporting; Investigation: Supporting)

Lan-Sun Chen, PhD (Data curation: Supporting; Investigation: Supporting; Methodology: Supporting; Visualization: Supporting)

Thi Trang Le (Data curation: Supporting; Investigation: Supporting; Methodology: Supporting)

Tim Krause (Data curation: Supporting; Investigation: Supporting; Methodology: Supporting)

Lukas F. Mager, MD (Methodology: Supporting; Validation: Supporting; Writing – review & editing: Supporting)

Tim Schmäche, PhD (Data curation: Supporting; Investigation: Supporting; Methodology: Supporting)

Daniel Stange, MD (Methodology: Supporting; Validation: Supporting; Writing – review & editing: Supporting)

Nikita Densinov, PhD (Data curation: Supporting; Investigation: Supporting; Methodology: Supporting)

Fabian Springer, PhD (Data curation: Supporting; Investigation: Supporting; Methodology: Supporting; Visualization: Supporting)

Alina Batzilla, PhD (Data curation: Supporting; Investigation: Supporting; Methodology: Supporting; Visualization: Supporting)

Michael Buettner, PhD (Data curation: Supporting; Investigation: Supporting; Methodology: Supporting; Validation: Supporting; Writing – review & editing: Supporting)

Sylvia Olberg, PhD (Data curation: Supporting; Investigation: Supporting; Methodology: Supporting)

Katharina Tillmanns (Data curation: Supporting; Investigation: Supporting; Methodology: Supporting)

Michael Zimmermann, PhD (Methodology: Supporting; Validation: Supporting; Writing – review & editing: Supporting)

Georg Zeller, PhD (Methodology: Supporting; Validation: Supporting; Writing – review & editing: Supporting)

Vibor Laketa, PhD (Methodology: Supporting; Validation: Supporting; Writing – review & editing: Supporting)

Mathias Heikenwälder, PhD (Methodology: Supporting; Validation: Supporting; Writing – review & editing: Supporting)

Alexander H. Dalpke, MD (Supervision: Supporting; Funding acquisition: Equal; Writing – review & editing: Supporting)

Christoph Stein-Thoeringer, MD (Conceptualization: Supporting; Supervision: Lead; Funding acquisition: Supporting; Validation: Supporting; Writing – review & editing: Supporting)

## Grant support

This research was funded by the Deutsches Zentrum für Infektionsforschung (DZIF, German Center for Infection Research) through Clinical-Leave stipend TI 07.001_021 and the Clinician-Scientist program and Stiftung für Krebs- und Scharlachforschung of The Medical Faculty Heidelberg to M.-L.P. C.S-T. received funding support from the Boehringer Ingelheim Foundation (Rise Up – Program) for this study. L.F.M., is funded through the German Cancer Aid (Max-Eder program. ID: 70114722). and the ERC starting grant SOAR (ID: 101115638). G.Z. was supported by the Federal Ministry of Education and Research (Mi-EOCRC grant no. 01KD2102E) and the European Research Council (grant no. ERC-2023-SyG-101118531: CartoHostBug).

## Data and Materials Availability

Publicly available transcriptomic data analyzed in this study were obtained from The Cancer Genome Atlas (TCGA). Data generated in this study and additional information on the analytic methods are available from the corresponding author upon reasonable request. Study materials are available from the corresponding author upon reasonable request, subject to availability and applicable institutional regulations.

## Notes

### Competing Interest Statement

The authors have declared no competing interest.

