## Supplementary Information for "*Fusobacterium nucleatum*-derived 2-hydroxybutyric acid drives metastasis in colorectal cancer"

*Corresponding author:

My-Lan Pianka, MD

My-lan.pianka@med.uni-heidelberg.de

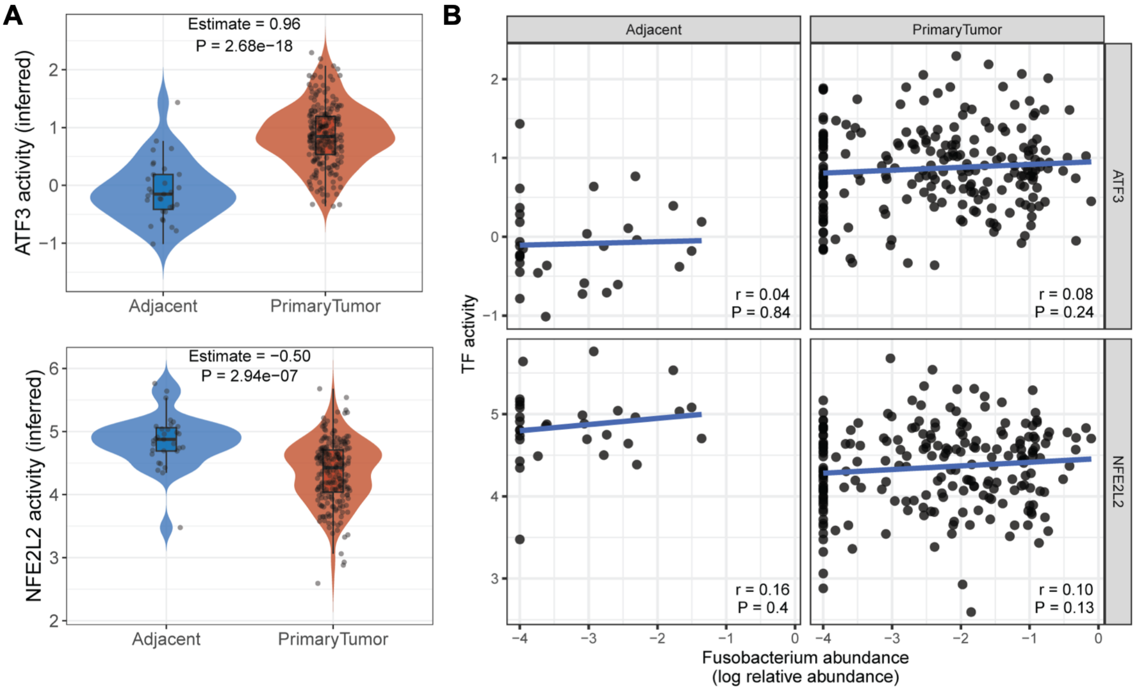


**S1: DoRothEA-based inference of ATF3 and NFE2L2 transcription-factor activity in the TCGA colorectal cancer cohort.** A) Inferred ATF3 and NFE2L2 transcription-factor activities in primary colorectal tumors and adjacent tissue, calculated using DoRothEA regulons. Violin plots show the distribution of inferred transcription-factor activity scores, with individual samples shown as points. Effect estimates and corresponding P values are indicated in the respective panels. B) Associations between Fusobacterium sp. relative abundance and inferred ATF3 or NFE2L2 transcription-factor activity, stratified by tissue compartment. Correlations were assessed using Pearson’s correlation analysis. Pearson’s correlation coefficients (r) and corresponding P values are indicated in each panel. Lines indicate linear fits, with shaded areas representing 95% confidence intervals.

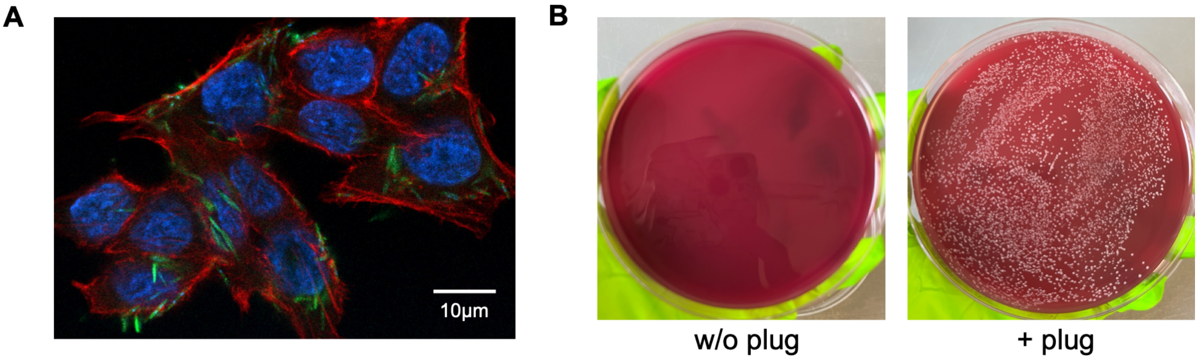


**S2: Validation of the adapted iHACS co-culture model using colorectal cancer cell lines.** A) Representative confocal microscopy images of HCT116 cells cultured with CFSE-labeled Fn at a multiplicity of infection (MOI) of 1. Following co-culture, cells were stained with phalloidin to visualize F-actin (red) and Hoechst (blue) to visualize nuclei. Images were acquired by confocal z-stack microscopy (Zeiss AiryScan). B) Representative agar plates following cultivation of transwell contents collected after Fn co-culture performed in the absence or presence of the butyl rubber-plug sealing. Colony growth following co-culture in the sealed system demonstrates recovery of viable, culturable bacteria under the adapted co-culture conditions.

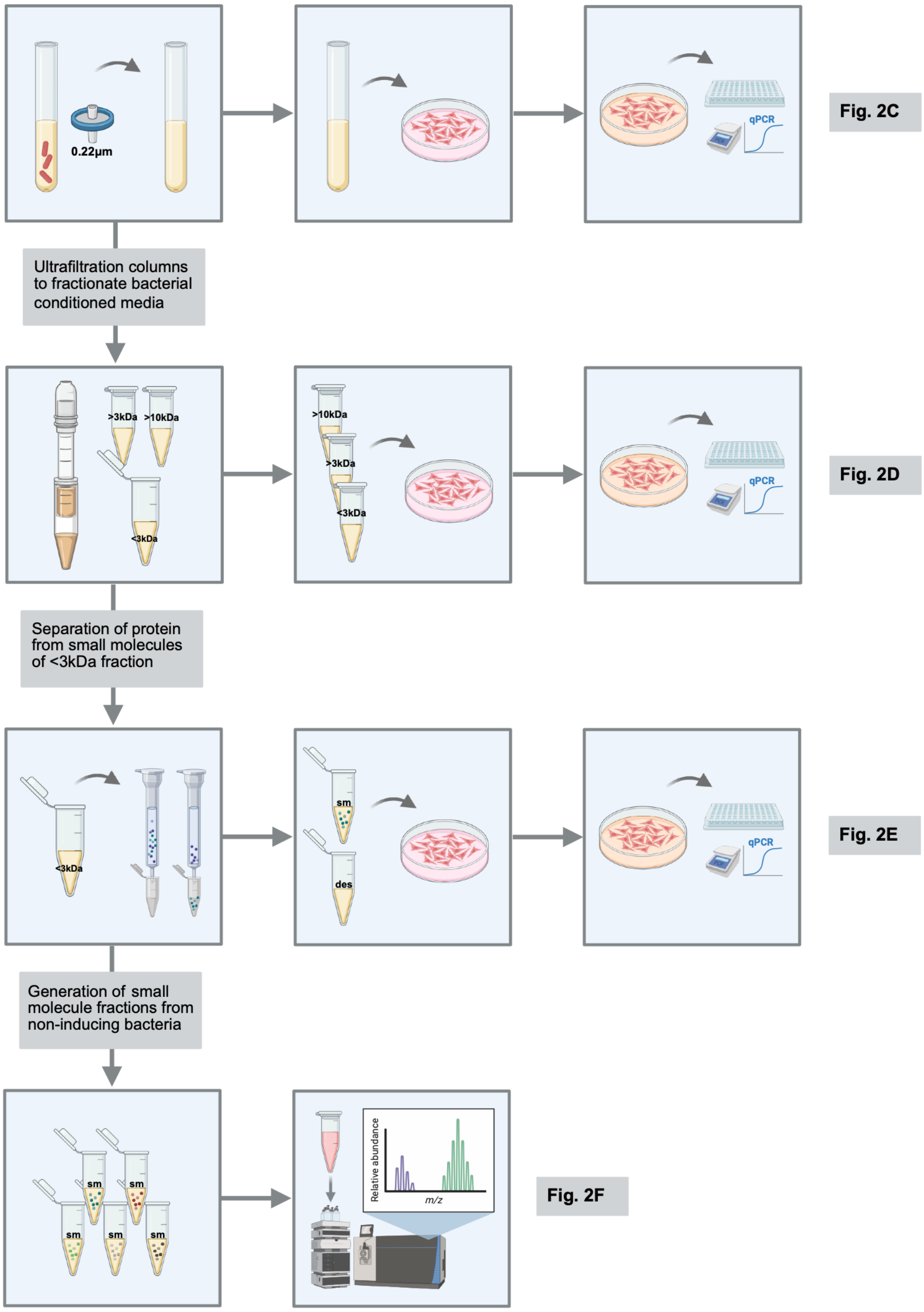



**S3: Bioactivity-guided fractionation and comparative metabolomics workflow for metabolite identification.** Schematic overview of the fractionation strategy used to identify 2-HB secreted by Fn. Sterile-filtered bacterial CM were initially screened for their ability to induce ATF3 gene expression in HCT116, using qRT-PCR as the functional readout. Fn CM was fractionated by molecular weight using ultrafiltration with defined molecular-weight cutoffs, and the resulting fractions were independently tested for ATF3-inducing activity. Bioactivity was retained in the <3kDa fraction, indicating that the active component was a low-molecular-weight molecule. The <3kDa fraction was further separated into protein-enriched and small-molecule fractions using desalting columns. ATF3 and ΔZip2 induction was associated with the column-retained small-molecule fraction. To identify candidate metabolites associated with this activity, CM from additional bacterial strains with no ATF3-inducing activity was processed analogously. The corresponding small-molecule fractions from active and inactive bacterial CM were subjected to comparative metabolomic profiling. Metabolite profiles were compared to identify metabolites enriched in the bioactive Fn-derived fraction relative to inactive fractions, yielding candidate metabolites associated with ATF3-inducing activity.

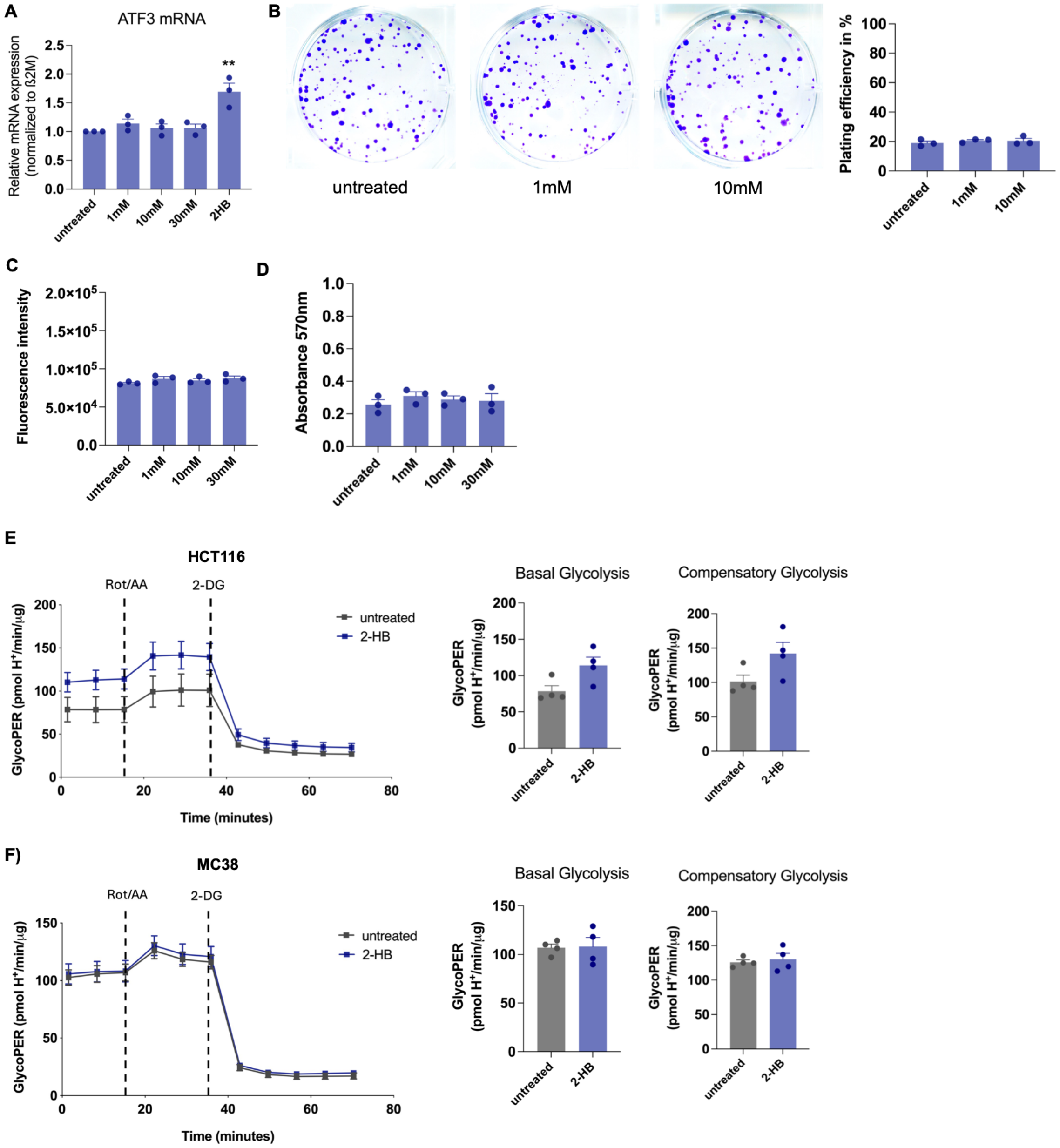



**S4: Functional characterization and specificity of the cellular response to 2-HB.**

A) ATF3 mRNA expression in HCT116 cells following treatment with 3-hydroxybutyrate (3-HB) or 2-HB as a positive control, determined by qPCR. B) Colony formation of HCT116 cells following 2-HB treatment. Representative wells and plating efficiency quantified using ImageJ are shown. C) CyQUANT Direct assay in HCT116 cells following 2-HB treatment, shown as fluorescence intensity. D) MTT assay in HCT116 cells following 2-HB treatment, shown as absorbance. E, F) Glycolytic activity of HCT116 and MC38 cells following 2-HB treatment, assessed using the Seahorse XF Glycolytic Rate Assay. Basal and compensatory glycolysis are shown as protein-normalized glycolytic proton efflux rate (glycoPER). Data are presented as mean ± SEM. Statistical significance was determined by one-way ANOVA followed by Dunnett’s multiple-comparisons test for (A-D) and paired two-tailed Student’s t-test for (E, F). **$p < 0.01$.

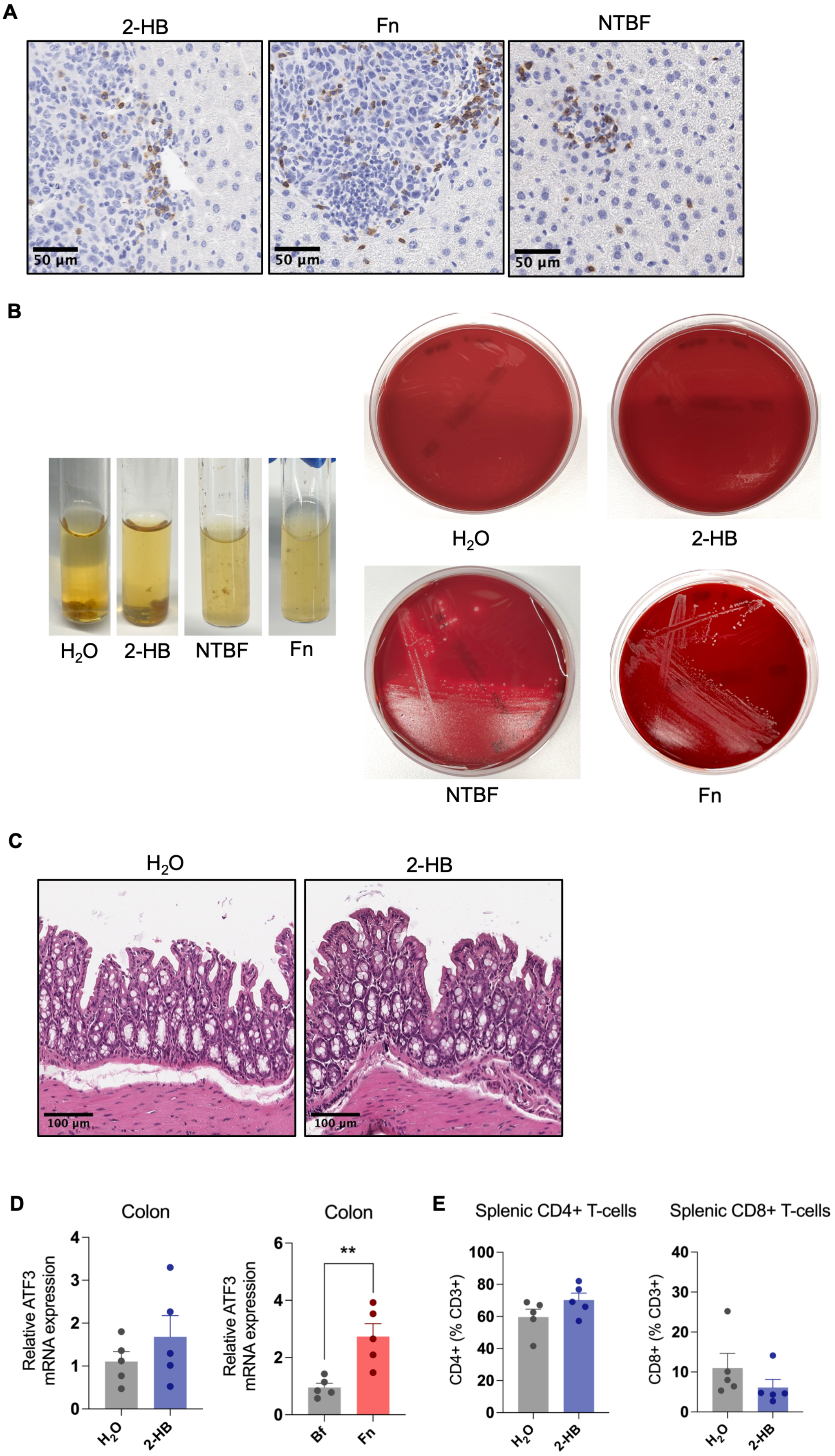

A
2-HB
50 µm
Fn
50 µm
NTBF
50 µm
B
$H_2O$
2-HB
NTBF
Fn
$H_2O$
2-HB
NTBF
Fn
C
$H_2O$
100 µm
2-HB
100 µm
D
Colon
Relative ATF3 mRNA expression
4
3
2
1
0
$H_2O$
2-HB
Colon
Relative ATF3 mRNA expression
6
4
2
0
**
Bf
Fn
E
Splenic CD4+ T-cells
CD4+ (% CD3+)
100
80
60
40
20
0
$H_2O$
2-HB
Splenic CD8+ T-cells
CD8+ (% CD3+)
40
30
20
10
0
$H_2O$
2-HB

**S5: Characterization of bacterial colonization, tissue morphology, and immune and stress responses in the in vivo model.** A) Representative CD3+ immunohistochemistry of liver sections from 2-HB-treated, Fn-colonized, and NTBF-colonized mice. B) Representative culture broth and plates used to confirm bacterial colonization. Fecal pellets were incubated in thioglycolate broth and subsequently plated under aerobic and anaerobic conditions; representative broth tubes and plates from anaerobic cultivation are shown. Bacterial identity was confirmed by MALDI-TOF mass spectrometry. C) Representative H&E-stained colon sections from water- and 2-HB-treated mice. D) Colonic ATF3 mRNA expression in water- versus 2-HB-treated mice and Fn- versus NTBF-colonized mice, determined by qPCR. E) Frequencies of splenic CD4+ and CD8+ T cells in water- and 2-HB-treated mice, determined by flow cytometry. Data are presented as mean ± SEM. Statistical significance in (D, E) was determined using unpaired two-tailed Student’s t-tests for the indicated pairwise comparisons. $**p < 0.01$.

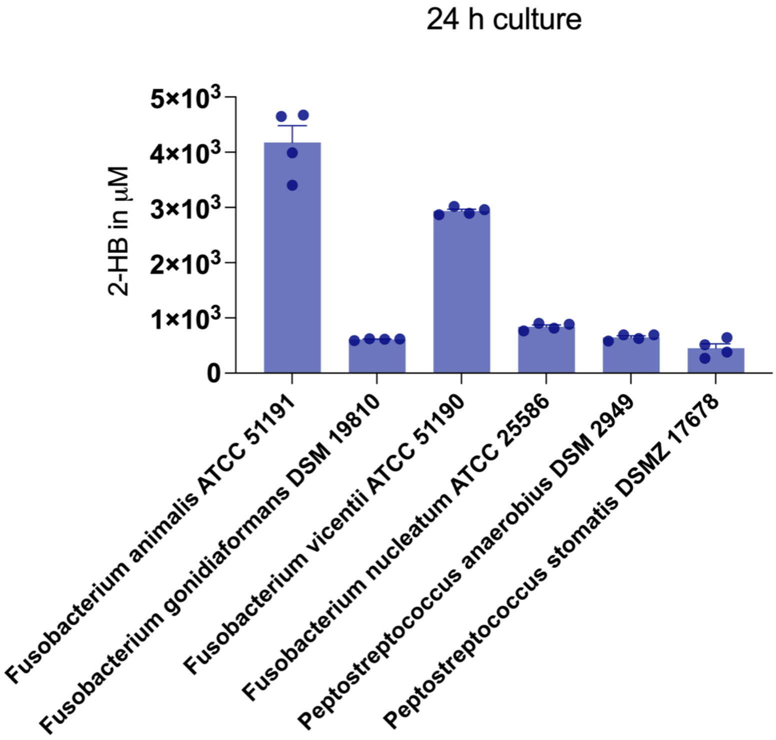


**S6: 2-HB abundance in CM from different bacterial species.**

The indicated bacterial reference strains were cultured under anaerobic conditions for 24 h, and 2-HB abundance in CM was determined by targeted metabolite analysis. Samples were collected after a fixed incubation period and were not normalized to bacterial biomass.

### Supplementary Materials & methods

#### Confocal microscopy of bacterial-CRC cell cocultures

Prior to coculture, bacterial cells were fluorescently labeled with carboxyfluorescein succinimidyl ester (CFSE; green, Invitrogen) and subsequently added to CRC cells in the modified iHACS system as described above. Following coculture for the indicated incubation period, the butyl rubber plugs were removed and the apical culture supernatants were collected for bacterial plating. Cell monolayers on the transwell membranes were washed twice with PBS and fixed with 4% paraformaldehyde (PFA) for 1 h. Following fixation and washing, F-actin was stained with red fluorescent phalloidin (Alexa Fluor™ 594, Invitrogen), followed by two washing steps. Nuclei were counterstained with Hoechst 33258 (Invitrogen), and samples were washed again before mounting the transwell membranes on microscope slides using mounting medium. Mounted samples were stored at 4°C until imaging.

Confocal fluorescence imaging was performed using an inverted Zeiss LSM900 point laser-scanning confocal microscope with Airyscan detector and ZEN Blue v3.1 software (Carl Zeiss Microscopy GmbH, Germany). CFSE-labeled bacteria, phalloidin-stained F-actin, and Hoechst-stained nuclei were visualized using the corresponding fluorescence channels.

#### Colony formation assay

Cells were seeded at 500 cells per well in 6-well plates and treated with the indicated metabolites or control conditions, with treatments renewed every 3 days. After 6 days, cells were fixed with methanol/acetic acid (3:1) and stained with 0.1% crystal violet. Colonies were quantified using ImageJ (NIH) following image thresholding and particle analysis (minimum area, 50 $pixels^2$; circularity, 0.2-1.0), with identical analysis parameters applied to all conditions.

#### Cell proliferation assay

Cell proliferation was assessed using the CyQUANT Direct Cell Proliferation Assay (Thermo Fisher Scientific) according to the manufacturer’s instructions. Cells were seeded in 96-well plates at a density of $1 \times 10^4$ cells per well and allowed to adhere overnight. Cells were subsequently treated with metabolites at the indicated concentrations for 24 h. CyQUANT Direct detection reagent was added to each well, and fluorescence was measured using a microplate reader according to the manufacturer’s recommended settings.

#### Cell viability and cytotoxicity assay

Cell viability was assessed using the CellTiter 96® Non-Radioactive Cell Proliferation Assay (MTT; Promega) according to the manufacturer’s instructions. Cells were seeded in 96-well plates at a density of $1 \times 10^4$ cells per well and allowed to adhere overnight. Cells were subsequently treated with metabolites at the indicated concentrations for 24 h. Following treatment, MTT-based detection was performed according to the manufacturer’s protocol, and absorbance was measured using a microplate reader.

#### Flow cytometric analysis of splenic immune cells

Splenic immune cells were analyzed by flow cytometry to assess T-cell populations. Single-cell suspensions were prepared from spleens and stained with fluorophore-conjugated antibodies

(Table S3) according to the manufacturer’s instructions (Miltenyi Biotec). Flow cytometric data were acquired using a MACSQuant Analyzer 10 (Miltenyi Biotec) and analyzed using FlowJo software (BD Biosciences). Cell populations were identified using sequential gating based on the indicated surface markers.
